# Culture-based genomic characterisation of oral Enterobacterales in clozapine-treated adults with treatment-resistant schizophrenia

**DOI:** 10.64898/2026.12.02.770970

**Authors:** Francesca McDonagh, Aneesa Mangalam Lonappan, Anna Tumeo, Maeve Louise Farrell, Elaine K. Murray, Brian Hallahan, Georgios Miliotis

**Affiliations:** Antimicrobial Resistance and Microbial Ecology Group, School of Medicine, University of Galway, Galway, Ireland; Personalised Medicine Centre, School of Medicine, C-TRIC, Altnagelvin Hospital, Ulster University, Derry, Londonderry, United Kingdom; Discipline of Psychiatry, School of Medicine, University of Galway, Galway, Ireland; Centre for One Health, Ryan Institute, University of Galway, Galway, Ireland

**Keywords:** Oral carriage, saliva, Enterobacterales, clozapine, treatment-resistant schizophrenia, whole-genome sequencing

## Abstract

Viable oral Enterobacterales are poorly characterised in people with treatment-resistant schizophrenia who receive clozapine. We conducted a cross-sectional study of 45 adults attending an outpatient service at University Hospital Galway, Ireland. We cultured a single saliva sample from each participant and characterised recovered isolates using antimicrobial susceptibility testing and whole-genome sequencing. Enterobacterales were recovered from 23 of 45 participants (51.1%, 95% Wilson confidence interval 37.0% to 65.0%). We recovered 26 isolates representing 15 species across eight genera and sequenced 25. The *Klebsiella oxytoca* species complex was the most frequently recovered group, accounting for eight isolates. Among the 25 isolates with recorded susceptibility results, two showed resistance to cefotaxime, including one that also showed resistance to ceftazidime. These findings describe viable oral Enterobacterales recovered from a defined outpatient cohort.

## 4. Introduction

Schizophrenia is a complex mental health disorder primarily characterised by disruption to perceptions and behaviours. Individuals with a diagnosis of schizophrenia require continuous antipsychotic drug treatment for effective symptom management. Individuals with a diagnosis of schizophrenia are documented to have a poorer quality of life and increased mortality (Hjorthøj et al., 2017). This observation is in part due to an increased incident rate of infection and infectious disease within this patient cohort (Pankiewicz-Dulacz et al., 2019, 2018). Use of antipsychotics has also been associated with an increased risk of infection in individuals with schizophrenia (Nersesjan et al., 2024). The second-generation antipsychotic clozapine which is the gold standard treatment for treatment resistant schizophrenia (TRS) has been noted for a strong association with respiratory infection (de Leon et al., 2020).

External impacts including infection are thought to be contributing risk factors to this heterogenous disorder. Infections as a risk factor are considered to contribute through two mechanisms, the direct impact of infection onto an individual and through immune system dysregulation (McDonagh et al., 2025). Infection has been identified as a potential trigger of the development of psychotic symptoms with complications in-utero including maternal infection have been routinely identified as increasing the likelihood of the development of schizophrenia in later life (Cheslack-Postava et al., 2015; Nielsen et al., 2016). Additionally, infection requiring hospitalisation in childhood has been associated with an increased risk of developing schizophrenia later in life (Blomstrom et al., 2014; Nielsen et al., 2014). Of all infection types, bacterial infections have been noted to have the strongest association with an enhanced risk of developing schizophrenia in adulthood (Nielsen et al., 2014).

Dysregulation in immune system function has been reported in individuals with a diagnosis of schizophrenia. Autoimmune disorders including celiac disease, multiple sclerosis, psoriasis, and autoimmune hepatitis have all been observed to have an association with the onset of schizophrenia (Benros et al., 2014; Cullen et al., 2019). Alterations in the function and expression of components from both the innate and the adaptive immune system has been reported in individuals with a schizophrenia diagnosis (Ermakov et al., 2022). These associations however do not occur in isolation, with correlation observed in regard to shared genes between individuals with an autoimmune disease and individuals with schizophrenia (Malavia et al., 2017).

Neuroinflammation has been observed in relation to the pathophysiology of schizophrenia where it is hypothesised to be prompted by the schizophrenia-associated risk factors including infection and immune dysfunction. One function of the neuronal cell microglia is to act as the immune cell of the central nervous system (CNS). Altered microglial cell activity has been related to the development of an array of psychiatric disorders (Lurie, 2018). While inflammation and immune dysregulation has been continually linked to schizophrenia, whether it is causal or consequential of the disease state is yet to be elucidated.

Evidence for a connection between the microbiome and schizophrenia has recently grown suggesting that gut microbiome alterations can influence pathophysiology, symptomology and potentially treatment efficiency (Tsamakis et al., 2022; Zhou et al., 2024). Research into this area is predominantly focused on the gut microbiome with the role of the oral microbiome being underreported. The oral microbiome is often characterised as dynamic and complex with high diversity. The different components of the oral cavity contribute to the formation of diverse niches within the oral microbiome (Deo and Deshmukh, 2019). The oral microbiome is unique in its proximity to the external environmental factors including but not limited to smoking, diet, and medications. The oral microbiomes’ connection with both oral and systemic health has been further elucidated in recent years. The health of the oral microbiome can aid in the progression of or protection from certain disease states. More recently, there has been studies examining different distinct components of the oral microbiome in relation to schizophrenia including the oropharyngeal and salivary microbiomes have been published (Qing et al., 2021; Yolken et al., 2021).

The Enterobacterales order, comprised of seven families, and over thirty genera, are typically found within the human gut microbiome. Numerous genera of Enterobacterales have been routinely associated with human infection including *Escherichia, Klebsiella, Enterobacter, Citrobacter, Serratia,* and *Shigella*. Members of Enterobacterales, including *Klebsiella* and *Serratia*, have been identified as priority pathogens for intensive research by the World Health Organisation (WHO) (World Health Organisation (WHO), 2017). Additionally, Enterobacteriaceae have repeatedly been suggested as potential microbial biomarkers for schizophrenia (Ma et al., 2020). A Mendelian randomisation study suggested a possible association between genetically predicted gut Enterobacteriaceae abundance and schizophrenia risk (Zhuang et al., 2020). Both the *Klebsiella* and *Serratia* genera have been observed to be increased in schizophrenia patients when compared to non-schizophrenia patients (Gao et al., 2022). Increases in the abundance of the *Escherichia* and *Shigella* genera has been observed following initiation of antipsychotic treatment when compared to first-episode drug-naive schizophrenia (Munawar et al., 2022). Enterobacterales are not regarded as commensal members of the oral microbiome, and their prevalence in psychiatric populations, particularly in schizophrenia, remains largely unexplored. However, they can act as pathobionts i.e. colonisers of the microbiome that can change into a pathogenic phenotype under certain conditions.

Viable oral carriage of Enterobacterales and its potential clinical relevance in clozapine-treated individuals remain poorly characterised. Here, we combined selective culture, antimicrobial susceptibility testing and whole-genome sequencing to characterise oral Enterobacterales carriage, antimicrobial resistance, virulence-associated genomic features, predicted plasmid content and genomic relatedness in individuals with TRS receiving clozapine.

## 5. Materials & Methods

### Participant recruitment and sample collection

We conducted a cross-sectional study of adults with treatment-resistant schizophrenia receiving clozapine through the Adult Acute Mental Health Unit outpatient service at University Hospital Galway, Ireland, between 2 May 2022 and 3 June 2022. Participants were eligible if they had received no systemic antibiotics in the preceding two months. Each participant provided written informed consent and one 2 mL unstimulated saliva sample. Samples were kept on ice and processed within four hours. Recorded participant variables included age, sex, smoking status, living situation, physical and mental health comorbidities, most recent white blood cell count, concomitant antipsychotic and antidepressant treatment, and current clozapine dose.

### Screening for Enterobacterales

Undiluted saliva (200 μL per plate) was inoculated onto CHROMagar Enterobacteria, Brilliance ESBL Agar, Brilliance CRE Agar and CHROMID Colistin R Agar. Plates were incubated aerobically at 37°C for 24 h. Following incubation, representative colonies displaying distinct colony morphologies and/or colours were selected and subcultured to purity before identification. Isolates were identified by MALDI-TOF mass spectrometry (Bruker microflex, Bruker Daltonics, Bremen, Germany), and isolates identified as Enterobacterales were stored at −80°C for subsequent analysis. A participant was classified as culture-positive when at least one Enterobacterales isolate was recovered from their saliva sample. Positive growth on selective media was used for isolate recovery.

### Antibiotic Susceptibility Testing

Antibiotic Susceptibility Testing (AST) was carried out using the Kirby-Bauer disk diffusion protocol (Jorgensen and J. D. Turnidge, 2007). The following antimicrobial agents were tested: cefpodoxime (10 µg), cefpodoxime/clavulanic acid (10/1 µg), ceftazidime (10 µg), cefotaxime (5 µg), cefoxitin (30 µg), cefalexin (30 µg), meropenem (10 µg), ertapenem (10 µg), ampicillin (10 µg), ciprofloxacin (5 µg) and chloramphenicol (30 µg). Susceptibility classification was performed using the European Committee on Antimicrobial Susceptibility Testing (EUCAST) v14.0 2024 clinical breakpoints for Enterobacterales. *Escherichia coli* strain ATCC 25922 was included as the quality control as per the EUCAST guidelines. Disk diffusion results for the 25 isolates are provided in **S1 Table.**

### DNA extraction and sequencing

DNA was extracted from 26 isolates using the QIAamp DNA Mini Kit (Qiagen, Germany) following the manufacturer’s instructions. DNA purity was measured using the Jenway™ Genova Nano Micro-volume Spectrophotometer (ThermoFisher Scientific, Waltham, MA, USA). DNA concentration was measured with the Qubit dsDNA High Sensitivity kit and the Qubit fluorometer 1.0 (ThermoFisher Scientific, Waltham, MA). Isolates with an A260/A280 ratio of at least 1.8 and a DNA concentration above 12.5 µg/mL underwent paired-end 150 bp sequencing on a DNBseq instrument (MGI Tech, China). Recorded sequencing depth ranged from 75× to 783× across the 25 genomes (**S2 Table**).

### Assembly, annotation and species identification

Quality check of sequence data was completed with FastQC v0.11.9 (Babraham Bioinformatics, 2019). Assemblies were generated with shovill v1.1.0 (Seeman, 2021). Quality check of the genomic assemblies was completed with QUAST v5.0.2 (Mikheenko et al., 2018). Annotation of genomic assemblies was conducted with PROKKA v1.14.5 (Seemann, 2014). Kraken v1.1.1 was used for initial genomic based taxonomic identification (Wood and Salzberg, 2014). Species assignments for sequenced isolates were based on average nucleotide identity comparisons with type-strain genomes using ANIclustermap v1.1.0 (Shimoyama, 2022). Final species assignments alongside the MALDI-TOF, Kraken and 16S rRNA results are reported in **S3 Table**.

### Genome annotation, sequence typing and plasmid prediction

Identification of Antimicrobial Resistance Genes (ARGs) and Virulence Factor (VFs) were performed using Abricate v1.0 with the Comprehensive Antibiotic Resistance Database (CARD), and the Virulence Factor Database (VFDB) respectively (Chen et al., 2016; Jia et al., 2017). Kleborate v2.2.0 was used to allocate resistance and virulence scores on isolates identified as members of the *Klebsiella* genus (Lam et al., 2021). Multilocus sequence types were assigned using mlst v2.35.0 with the available species-specific PubMLST schemes.

Plasmid-associated sequences were predicted using MOB-recon from MOB-suite v3.1.0 and typed using MOB-typer from MOB-suite v3.1.8 (Robertson and Nash, 2018).

### Phylogenetic analysis

All publicly available genomes of *Raoultella ornithinolytica* (n=238) and of *Serratia liquefaciens* (n=96), were downloaded from the GenBank database (accessed 9th April 2025) to provide a wider genomic context to *R. ornithinolytica* strains GABERO07, GABERO27 and GABERO32 and to *S. liquefaciens* strains GABESL12, GABESL14 and GABESL48, respectively. The reference genomes of taxonomic neighbours *R. electrica* DSM102253/1GB, and *S. grimesii* BXF1, were included as outgroups, respectively. Anomalous assemblies and metagenome assembled genomes (MAGs) were excluded from curated datasets.

Multiple sequence alignments of 1 668 core genes for *R. ornithinolytica* and 2 029 core genes for *S. liquefaciens* were generated with MAFFT v.7471 (Katoh, 2013). Maximum-likelihood phylogenies were inferred using RAxML-NG v1.2.2 with 500 bootstrap replicates (Stamatakis, 2014). Visualisation of the tree was conducted with ITOL (Letunic and Bork, 2024). A monophyletic clade of *R. ornithinolytica* genomes: GABERO27, GABERO32, ASM2537684, ASM3028364, ASM3578715, and PRJEB18670, was examined by calculating pairwise Single Nucleotide Polymorphisms (SNP) distances across their 4 693 shared core genes, using ASM2537684 as the reference. Similarly, a monophyletic clade of *S. liquefaciens* genomes including GABESL12, GABESL14, ASM415388, ASM4075807, ASM4075811, and 56089_E02, was analysed by comparing their 4 341 shared core genes, with ASM415388 serving as the reference. SNP distance was calculated with [snippy](https://github.com/tseemann/snippy).

### Statistical analysis

We calculated the proportion of participants with culture-detected Enterobacterales and a two-sided 95% Wilson confidence interval. Age was summarised descriptively. We used two-sided Fisher exact tests for exploratory comparisons of recorded sex, smoking status, living situation and antidepressant use between culture-positive and culture-negative participants. We used the two-sided Fisher–Freeman–Halton exact test for the three white blood cell count categories.

## 6. Results

We sampled 45 adults. Their mean age was 47.6 years (standard deviation 12.3, range 25–81), and 32 of 45 (71.1%) were male (**Table 1)**. Enterobacterales were recovered from 23 of 45 participants (51.1%, 95% Wilson confidence interval 37.0% to 65.0%). Three of the 23 culture-positive participants yielded more than one species (13.0%).

**Table 1.**
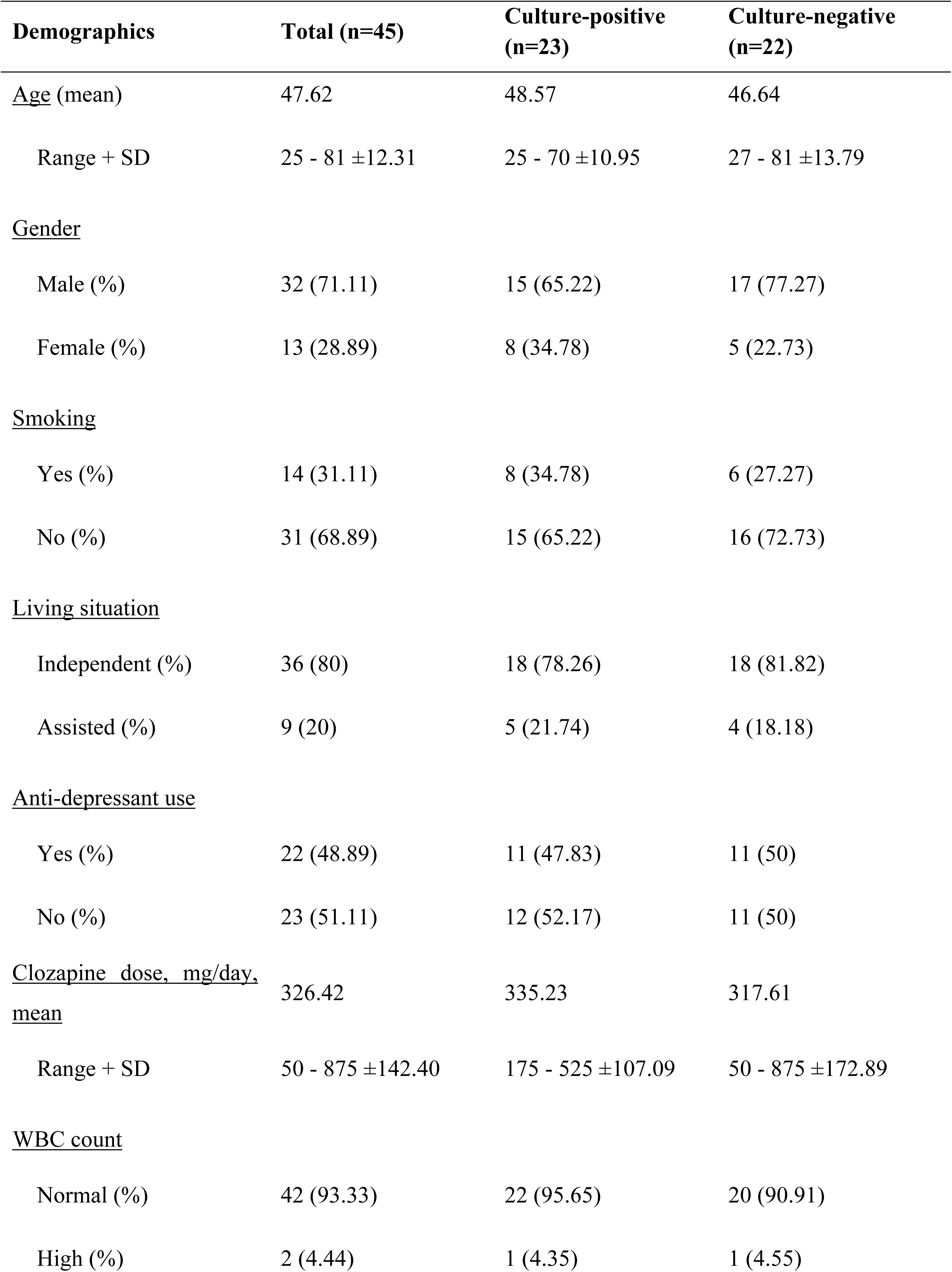
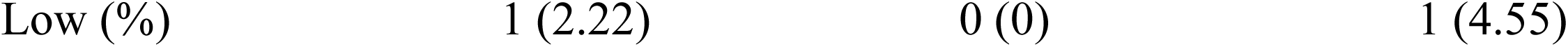
Characteristics of participants by saliva culture result.

| **Demographics** | **Total (n=45)** | **Culture-positive (n=23)** | **Culture-negative (n=22)** |
|---|---|---|---|
| Age (mean) | 47.62 | 48.57 | 46.64 |
| Range + SD | 25 - 81 ±12.31 | 25 - 70 ±10.95 | 27 - 81 ±13.79 |
| Gender |  |  |  |
| Male (%) | 32 (71.11) | 15 (65.22) | 17 (77.27) |
| Female (%) | 13 (28.89) | 8 (34.78) | 5 (22.73) |
| Smoking |  |  |  |
| Yes (%) | 14 (31.11) | 8 (34.78) | 6 (27.27) |
| No (%) | 31 (68.89) | 15 (65.22) | 16 (72.73) |
| Living situation |  |  |  |
| Independent (%) | 36 (80) | 18 (78.26) | 18 (81.82) |
| Assisted (%) | 9 (20) | 5 (21.74) | 4 (18.18) |
| Anti-depressant use |  |  |  |
| Yes (%) | 22 (48.89) | 11 (47.83) | 11 (50) |
| No (%) | 23 (51.11) | 12 (52.17) | 11 (50) |
| Clozapine dose, mg/day, mean | 326.42 | 335.23 | 317.61 |
| Range + SD | 50 - 875 ±142.40 | 175 - 525 ±107.09 | 50 - 875 ±172.89 |
| WBC count |  |  |  |
| Normal (%) | 42 (93.33) | 22 (95.65) | 20 (90.91) |
| High (%) | 2 (4.44) | 1 (4.35) | 1 (4.55) |
| Low (%) | 1 (2.22) | 0 (0) | 1 (4.55) |

In total, 26 isolates representing 15 species across eight genera were recovered. We sequenced 25 isolates. *Serratia liquefaciens* GABESL21 could not be revived and was excluded from genome analysis. Among the 25 sequenced isolates, eight belonged to the *Klebsiella oxytoca* species complex (32.0%), three were S. liquefaciens (12.0%) and three were *Raoultella ornithinolytica* (12.0%) (**Fig 1 and S3 Table**). Fourteen isolates had assigned sequence types, representing 13 distinct sequence types. One additional isolate carried a single-locus variant of ST88. The genomes of *Pantoea piersonii* GABEKP28, originally reported as *Kalamiella piersonii*, and *Escherichia coli* GABEEC10 (ST127) were described previously (McDonagh et al., 2024, 2023).

**Figure 1.**
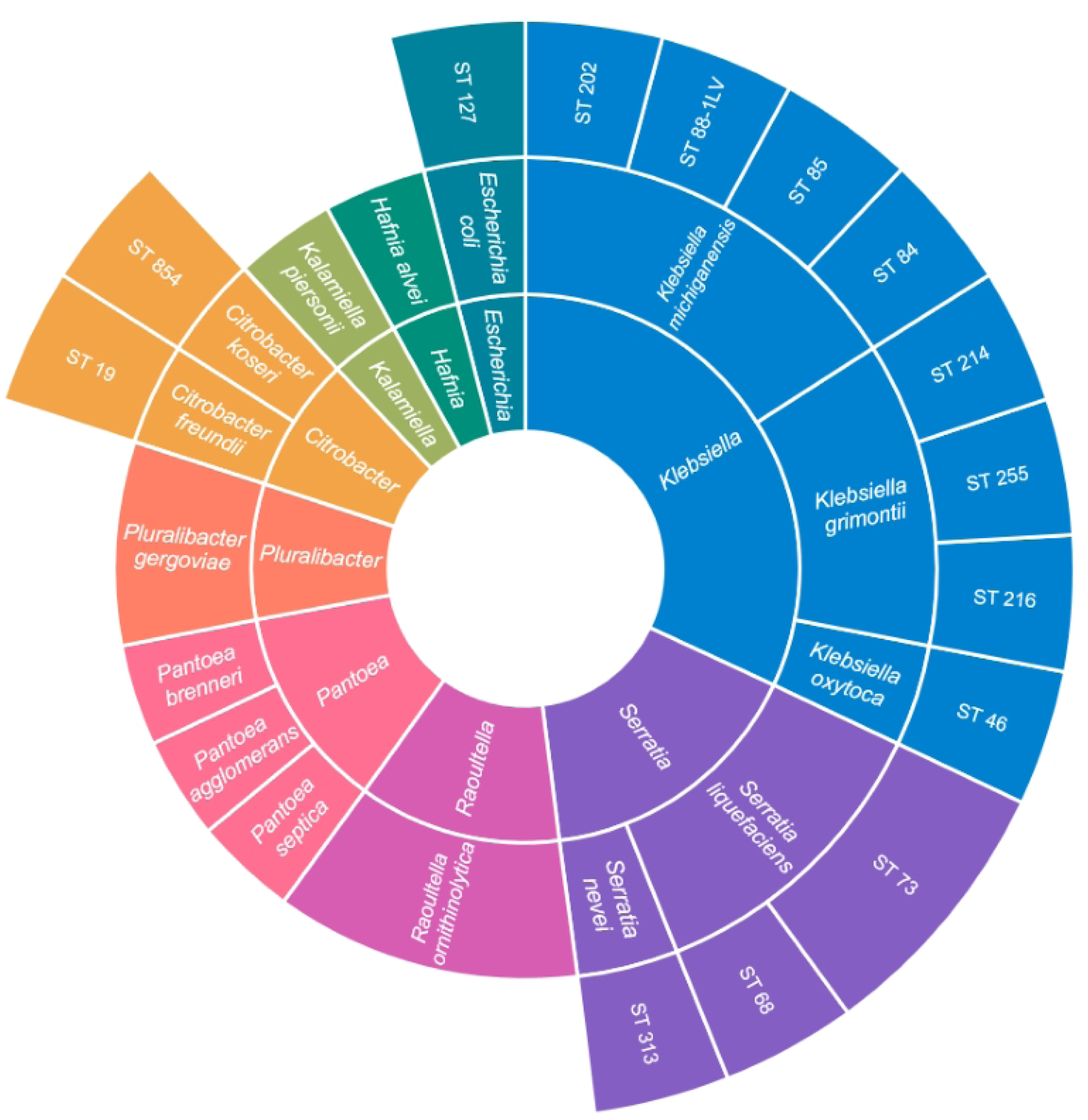
Taxonomic and sequence type distribution of oral Enterobacterales isolates. Distribution of genera, species and multilocus sequence types (STs) among Enterobacterales isolates recovered from study participants.

Of the 25 isolates tested, 14 (56.0%) were resistant to ampicillin and two (8.0%) were resistant to cefotaxime. One of the two cefotaxime-resistant isolates was also resistant to ceftazidime. Three of 22 isolates with interpretable ciprofloxacin results were resistant (13.6%). Six of 25 isolates met the cefoxitin screening cutoff (24.0%), and two of 25 met the chloramphenicol screening cutoff (8.0%) (**S1 Table**).

Across the 25 sequenced isolates, we identified 89 distinct resistance-associated annotations, with a mean of 38 annotations per genome (range 26–51) (**Fig 2 A,B and S4 Table).** Across the collection, we detected nine class A and four class C β-lactamase gene annotations. Additionally, five ARGs were detected on predicted plasmid sequences in four isolates – *P. agglomerans* GABEPA03, *E. coli* GABEEC10, *P. piersonii* GABEKP28 and *P. septica* GABEPS69. Virulence screening identified 162 distinct VFDB annotations across the 25 genomes, with a mean of 52 annotations per genome (range 34–122) (**S5 Table**). *E. coli* GABEEC10 carried the largest number of virulence-associated annotations (n=122) **(Figure 3A)**. Five of the eight isolates in the *K. oxytoca* species complex (62.5%) had a non-zero Kleborate virulence score. MOB-suite identified 77 predicted plasmid-associated sequences, of which 16 (20.8%) were classified as potentially conjugative, 22 (28.6%) as mobilisable and 39 (50.6%) as non-mobilisable. Twenty-three replicon types were identified, most commonly IncFII (n=12), ColRNAI_rep_cluster_1987 (n=10) and IncFIB (n=9). IncF-family replicons were detected in multiple species (**Fig 3B**). Twelve predicted plasmid cluster IDs occurred in more than one isolate **(Figure 3C** and **S6 Table)**. Only two genomes, *S. liquefaciens* GABESL12 and *Hafnia alvei* GABEHA44, were not observed to have any predicted plasmid contigs. Predicted plasmid cluster AH156 was detected in four isolates representing two *Klebsiella* species.

**Figure 2.**
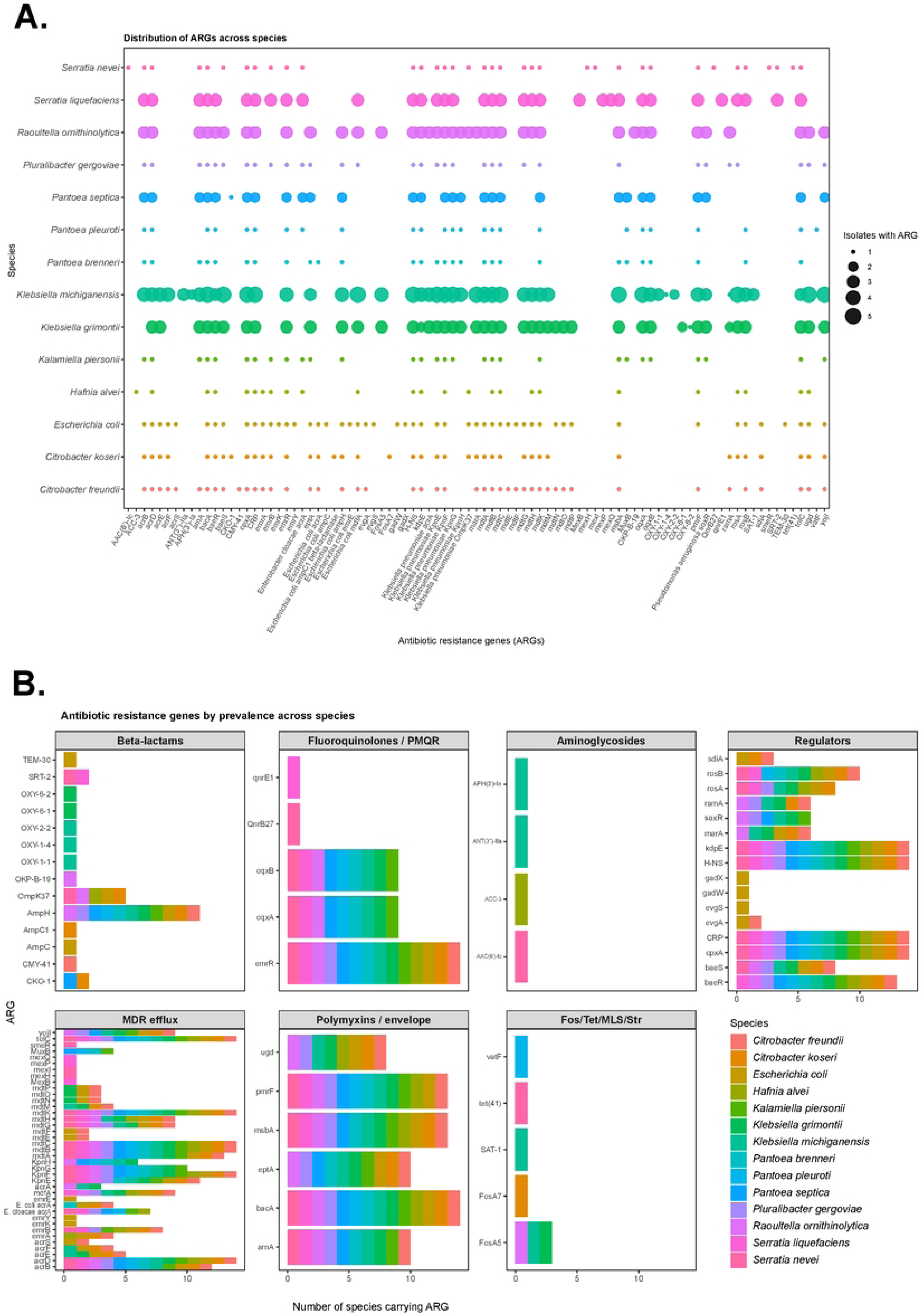
Distribution of resistance-associated gene annotations across Enterobacterales isolates. **(A)** Bubble plot showing the distribution of resistance-associated gene annotations across species, grouped by antimicrobial class or functional category. Bubble size indicates the number of isolates carrying each annotation. **(B)** Number of species carrying resistance-associated annotations within each functional category, including aminoglycoside resistance, β-lactam resistance, fluoroquinolone/PMQR, fosfomycin/tetracycline/macrolide-lincosamide-streptogramin/streptothricin-associated determinants, multidrug efflux systems, polymyxin/LPS modification pathways and global regulatory systems.

**Figure 3.**
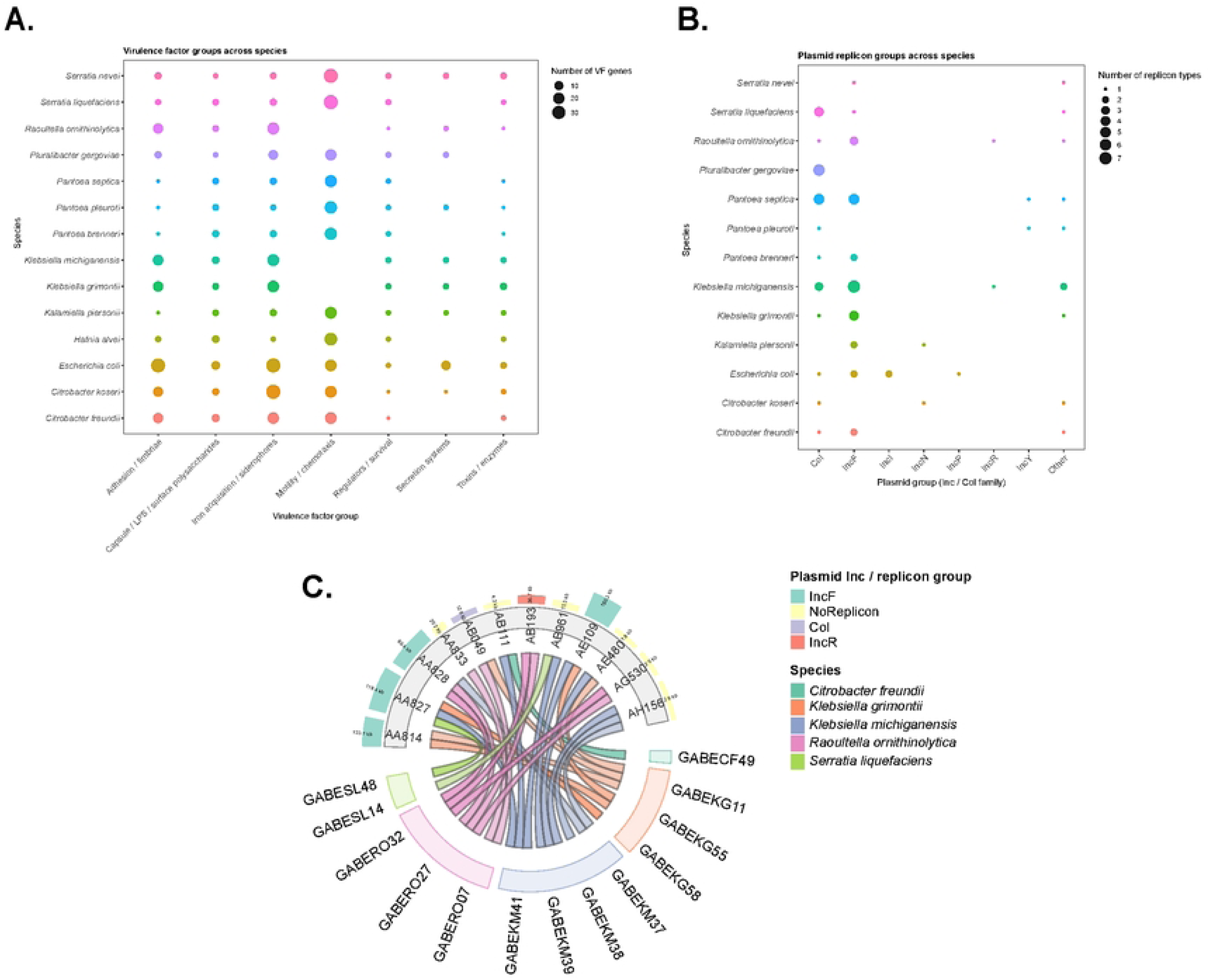
Virulence-associated gene profiles and predicted plasmid content across Enterobacterales isolates. **(A)** Bubble plot showing the distribution of virulence-associated gene categories across species. Bubble size indicates the number of detected virulence-associated gene annotations within each category. **(B)** Distribution of predicted plasmid replicon families across species. Bubble size indicates the number of detected replicon types. **(C)** Chord diagram linking predicted plasmid clusters to the isolates in which they were detected. Isolates are grouped by species.

ANI was used as an initial measure of genome-wide similarity, whereas strain-level relatedness was evaluated using core-genome SNP distances within the corresponding phylogenetic context. *S. liquefaciens* GABESL12 and GABESL14 shared 99.71% ANI but differed by 1,062 core-genome SNPs, indicating that the isolates were not genomically indistinguishable. Their closest genome within the comparison dataset was NCTC10861, originally recovered from a leg ulcer in the United Kingdom in 1972. Within this clade, SNP distances ranged from 113 to 1 086 SNPs **(Figure 4A)**.

**Figure 4.**
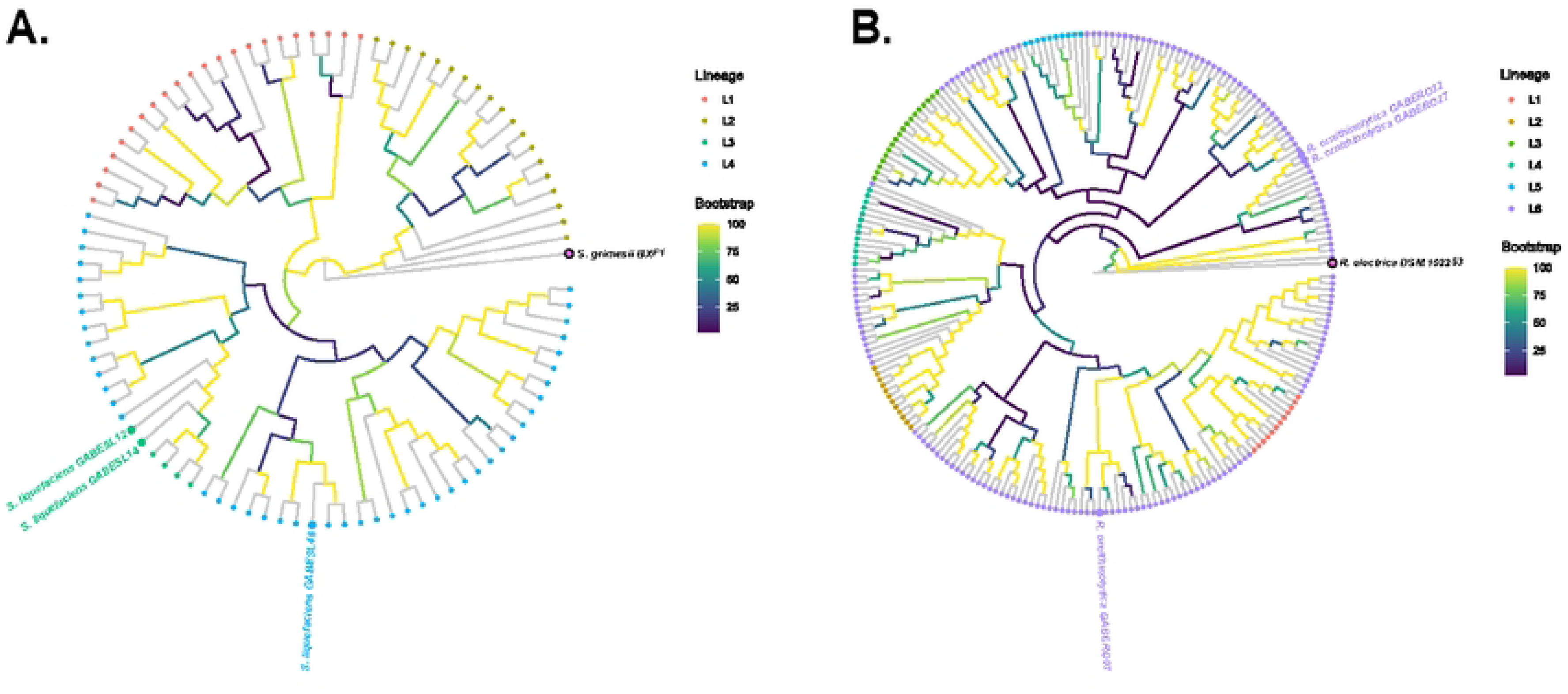
Core-genome phylogenetic context of *S. liquefaciens* and *R. ornithinolytica* isolates recovered from the study cohort. **(A)** Maximum-likelihood phylogeny inferred from the concatenated core-gene alignment of *S. liquefaciens*, including study isolates GABESL12, GABESL14 and GABESL48, together with publicly available reference genomes. *Serratia grimesii* BXF1 was included as an outgroup. Bootstrap support values are indicated. **(B)** Maximum-likelihood phylogeny inferred from the concatenated core-gene alignment of *R. ornithinolytica*, including study isolates GABERO07, GABERO27 and GABERO32, together with publicly available reference genomes. *Raoultella electrica* DSM 102253 was included as an outgroup. Bootstrap support values are indicated. Pairwise core-genome SNP distances for the focal isolate clusters are described in the text.

*R. ornithinolytica* GABERO27 and GABERO32 were recovered from different participants sampled on the same date and shared 99.99% ANI. No SNP differences were detected between GABERO27 and GABERO32 in the focal-clade core-genome alignment (**Figure 4B**). In contrast, GABERO07, recovered from a third participant on a different date, differed from GABERO27 and GABERO32 by 14,432 and 14,417 SNPs, respectively.

In exploratory comparisons of culture-positive and culture-negative participants, the exact P values were 0.514 for recorded sex, 0.749 for smoking status, 1.000 for living situation, 1.000 for antidepressant use and 0.739 for white blood cell count category (**Table 1**). Because all participants received clozapine, this cohort could not assess the effect of clozapine exposure itself.

## 7. Discussion

Viable Enterobacterales were recovered from the saliva of 23 of 45 clozapine-treated individuals with TRS, yielding 26 isolates representing 15 species across eight genera. Combining culture with whole-genome sequencing characterised the organisms present and their resistance-associated annotations, virulence-associated loci and predicted plasmid content. These findings extend the microbiological description of oral carriage in a population for which isolate-level data remain limited.

The oral colonisation rate of viable pathogens in this patient cohort (51.11%) is notable. Costa et al. reported oral Enterobacteriaceae in 10.8% of selected controls and 43.2% of patients undergoing peritoneal dialysis (Costa et al., 2021a, 2021b). Additionally, the colonisation rate of Enterobacterales in healthcare workers has been reported to be 24 %, while the colonisation rate in immunocompromised individuals is approximately 60 % (Benicio Bastos Rocha et al., 2007; Leão-Vasconcelos et al., 2015). The colonisation rate of Gram-negative antibiotic-resistant organisms including Enterobacterales in patients who are residents in long-term care facilities was observed to be 38 % (M. N. T. Le et al., 2020). Differences in populations and culture methods limit direct comparisons. Reports of infection during clozapine treatment (Chrétien et al., 2023) and the documented interaction between antibiotics (i.e. ciprofloxacin) and clozapine (Meyer et al., 2016) require clinical consideration.

Enterobacterales are not commensal members of the oral microbiome, with their colonisation of the oral cavity potentially attributed to the presence of orthodontic appliances, pre-existing oral and/or systemic disease, poor oral hygiene and external factors including antibiotic use and smoking (M. N.-T. Le et al., 2020). Some genera identified, such as *Klebsiella*, *Citrobacter* and *Enterobacter* account for 3-20 % of global respiratory tract infections (Atia et al., 2018; Miriti et al., 2023). Increased rates of Enterobacterales including *H. alvei* and *K. pneumoniae* have been linked to increased immune activity hypothesised to contribute to the inflammation implicated in the pathogenesis of schizophrenia (Maes et al., 2021). In this study, *Klebsiella* was the predominantly recovered genus. Oral carriage of *Klebsiella* has been linked to enhanced persistence in hospital environments, particularly in biofilms on surfaces and drains (Kitamoto et al., 2020). Increases in *Klebsiella* in the microbiome have been linked to antipsychotic drug treatment (Ioannou et al., 2024; Pan et al., 2022). These observations are consistent with previous reports linking antipsychotic exposure with microbiome alterations.

Phenotypic resistance included cefotaxime and ciprofloxacin resistance. IncF-family replicons occurred across multiple species. These replicons have been linked to antimicrobial resistance in Enterobacterales (Rozwandowicz et al., 2018). However, the short-read assemblies supported predictions of plasmid content. Plasmid structure, gene location and transferability require confirmation. Large-scale metagenomic studies have similarly shown that the oral cavity can harbour species-specific resistance-associated gene repertoires shaped by niche-specific pressures (Carr et al., 2020).

Several virulence-associated annotations, including *gmhA/lpcA*, *luxS*, *fepA* and *entB*, also have roles in bacterial physiology (Brooke and Valvano, 1996; Gehring et al., 1997; Niazy, 2021). Their detection describes the genomic repertoire of the isolates but does not establish direct evidence for enhanced virulence.

Phylogenomic analysis identified very close genomic relatedness between *R. ornithinolytica* GABERO27 and GABERO32, which were recovered from distinct participants who attended the outpatient clinic on the same day. No core-genome SNP differences were detected between *Raoultella ornithinolytica* GABERO27 and GABERO32 in the focal-clade comparison. The isolates came from different participants sampled on the same day. Previous studies have demonstrated that oral microorganisms can be shared between individuals and that saliva may facilitate microbial dispersal (Valles-Colomer et al., 2023). The exact timing and route of acquisition in our cohort remain unresolved.

Exploratory comparisons, including those for smoking status and antidepressant use, detected no statistically significant differences between participants with and without culture-detected oral Enterobacterales (all *P* > 0.05). Smoking has been associated with changes in oral microbial composition, although whether it consistently favours aerobic or anaerobic taxa remains unclear (Prince et al., 2024; Wu et al., 2016). Antidepressants including Amitriptyline has been reported to influence the oral microbial community albeit to a lesser extent (Ninomiya et al., 2022). Co-occurring exposures and differences in sampling and sequencing methods complicate the identification of factors associated with oral carriage (Bang et al., 2023; Roca et al., 2024).

By combining selective culture, susceptibility testing and whole-genome sequencing, this study characterised viable oral Enterobacterales recovered from a defined cohort of clozapine-treated outpatients. The findings document carriage at the time of sampling. Longitudinal studies with comparison groups could assess whether carriage persists, differs between treatment groups or is associated with subsequent infection.

## 8. Conclusion

Viable Enterobacterales were recovered from saliva in 23 of 45 clozapine-treated adults with treatment-resistant schizophrenia. The recovered isolates spanned 15 species, and the *K. oxytoca* species complex was the most frequently recovered group. These findings provide a basis for longitudinal studies of oral carriage and its clinical relevance.

## 10. Data availability

Sequence accessions for the isolates analysed in this study are listed in S3 Table. Draft genome assemblies for 22 isolates are available in GenBank under BioProject PRJNA1235157. Three additional isolates included in this study, GABEKP28, GABEEC10 and GABEPS69, have been described previously.

## 12. Ethics approval

The Galway University Hospital Clinical Research Ethics Committee approved the BEACON study (C.A. 2789). All participants provided written informed consent before sample collection.

## 13. Acknowledgements

The authors acknowledge the nursing staff from the Adult Acute Mental Health Unit (AAMHU) at University Hospital Galway for their support and assistance with this study and the University Hospital Galway Microbiology Department for facilitating access to MALDI-TOF MS.

